# Thioflavin X enhances fluorescence-based detection of Aβ(1-42) aggregates

**DOI:** 10.64898/2026.12.03.771090

**Authors:** Lara G. Dresser, Jamieson A. L. Howard, Thomas N. Snaddon, Lisa-Maria Needham, Donato Conteduca, Steven F. Lee, Mark C. Leake, Steven D. Quinn

## Abstract

Misfolding and aggregation of amyloidogenic peptides into neurotoxic species is a major hallmark of neurodegenerative disease. The Thioflavin T (ThT) fluorescent probe is the gold-standard reporter of aggregation kinetics, however, it lacks sensitivity to the earliest crucial nucleation stages. To circumnavigate this problem, derivatives such as Thioflavin X (ThX) have emerged, indicating improved oligomer affinity and intensity enhancements upon interaction with peptides implicated in Parkinson’s disease. Here, we characterize the fluorescence response of ThX in the presence of Aβ(1-42) aggregation, a key signature of Alzheimer’s disease. We find that ThX outperforms ThT in terms of brightness and binding affinity *in vitro* while not altering aggregate morphologies, enabling quantification of otherwise inaccessible aggregates at the single-particle level across a wide range of environmental conditions. Our findings establish that ThX offers improved fluorescence-based detection of Aβ(1-42) aggregate populations compared with ThT, with enhanced sensitivity to early-stage aggregation under selected experimental conditions. In particular, ThX provides substantially enhanced fluorescence lifetime responses upon interaction with pre-aggregated species and facilitates the detection of approximately three-fold more species by single-particle imaging. More broadly, ThX offers a promising route towards resolving the heterogeneity of amyloid assembly, opening new opportunities for the fluorescence-based investigation of aggregation processes implicated in neurodegenerative disease.

## Introduction

Alzheimer’s disease is characterized by the formation of extracellular protein aggregates composed of the β-amyloid (Aβ) peptide^1, 2, 3^. Research has focussed on understanding the molecular mechanisms governing Aβ self-assembly^2^, quantifying aggregate structure^4^ and dynamics^5^, establishing the thermodynamics of their formation^6^, and elucidating the mechanisms of toxicity^7, 8^, inhibition^3^ and clearance^9^. Early work pointed towards large β-sheet rich fibrils and plaques as being the predominant pathological hallmarks^10^, but focus has now shifted towards smaller soluble assemblies or “oligomers” as being orders of magnitude more harmful^11^. Open questions related to oligomer structure and function still exist – for example, it is not clear which oligomers are the most neurotoxic, their mechanisms of toxicity are yet to be fully established, and it is unclear how they dynamically interact. Nevertheless, it is clear they are transiently formed during fibrillization, are highly heterogeneous, and account for a significant fraction of the Aβ pool.

Of particular interest are aggregates composed of the Aβ(1-42) peptide due to their ability to form distinct oligomeric species that self-assemble into protofibrils, and their link to Alzheimer’s disease pathogenesis. Unfortunately, detection and characterization of Aβ(1-42) oligomers has proved to be a major challenge, owing in part to a lack of sensitive tools capable of assessing the earliest stages of the aggregation pathway^12^. On the one hand biophysical approaches utilizing fluorescently-tagged peptides have offered insights into the oligomerization processes *in vitro*^13, 14, 15^, but the requirement for a label within the peptide sequence can be perturbative^16^. Disentangling photophysical phenomenon induced by the local environment (for example shifts in pH or ionic strength) versus those induced by aggregation can also be challenging. On the other hand, oligomer-detection strategies involving lifetime analysis of intrinsically fluorescent amino acids suffer from high concentration demands^17, 18^. Techniques employing extrinsic fluorescent probes such as Thioflavin T (ThT) have thus been used widely for the detection of fibrils and plaques, and are considered “gold standards” owing to their ability to detect large, aggregated forms. As previously reported, the benzylamine and benzathiole rings in ThT freely rotate around the dye’s shared carbon bond, with rotation efficiently quenching excited states. By contrast, dye attachment to binding pockets on β-sheet rich aggregates restricts rotation leading to an enhanced fluorescence quantum yield and emission intensity^19^. However, the mechanism is inherently non-linear and the probe is unable to effectively differentiate between a large number of disordered versus a small number of ordered aggregates. Furthermore, poor photophysical properties coupled with a low binding affinity makes ThT (and similar probes such as Congo Red) unsuitable for oligomer characterization^19, 20, 21, 22, 23, 24, 25, 26, 27, 28, 29, 30^. Substantial efforts have therefore been directed towards the development of fluorescent probes with enhanced photophysical and binding properties for the sensing and characterization of Aβ morphologies^31, 32, 33, 34^.

Beyond ThT, several alternative fluorescent probes have been developed to improve the detection and characterisation of soluble Aβ oligomers and prefibrillar aggregates. For example, the boron-dipyrromethene-based probe BoDipy-Oligomer demonstrated an ability to monitor dynamic oligomer formation in vitro, and offers a route towards Aβ oligomer staining in vivo^35^. Near-infrared probes have also attracted considerable interest due to their potential for imaging Aβ in complex environments. These include PTO-29, a probe which recognises Aβ oligomers with high selectivity^36^, and quinoline-derived half-curcumin-dioxaborine (Q-OB) which enables Aβ self-assembly kinetics to be monitored in cerebrospinal fluid^37^.

Other approaches have exploited differences in the fluorescence response of probes to distinct aggregate conformations. For instance, the probe pTP-TFE has been used to investigate different stages of amyloid assembly^38^ while alternatives such as aminoaphthalene 2-cyanoacrylate-spiropyran (AN-SP) and the triazole-containing boron-dipyrromethene (taBODIPY) have targeted early-stage oligomers^39^. Despite these advances, the development of fluorescent probes that combine strong fluorescence enhancement, sensitivity to heterogeneous aggregate populations and compatibility with single-particle characterisation remains an important objective.

In a recent development, the ThT derivative Thioflavin X (ThX), demonstrated remarkable optical and structural properties in response to cross-β sheet rich aggregates of α-synuclein, effectively outperforming Thioflavin T and motivating its use for detection of other amyloidogenic forms^40^. Of particular note, the probe displayed a 5-fold brightness (integrated fluorescence intensity) enhancement relative to ThT *in vitro*, and offered lower binding affinity, rendering characterization of single oligomers possible without the need for covalently-attached probes. In this work, we characterize and evaluate the fluorescence response of ThX interacting with Aβ(1-42) aggregates under a range of environmental conditions known to promote distinct morphologies. We benchmark the performance of ThX against ThT and highlight the potential of ThX to facilitate single-aggregate quantification and the characterization of aggregate heterogeneity. In line with previous observations, we demonstrate that ThX offers a 3 - 6 fold intensity improvement relative to ThT under the conditions tested, and suggest that it should be seriously considered as a ThT replacement for the sensitive and specific detection and characterization of Aβ(1-42) species *in vitro*.

## Methods

### Aβ(1-42) Preparation

Lyophilized Aβ(1-42) was purchased from Cambridge Bioscience and used without additional purification. Peptides were suspended in 100 % 1,1,1,3,3,3-hexafluoto-2-propanol (HFIP) and incubated at room temperature for complete monomerization as previously described^13^. HFIP was then removed from aliquots by desiccation under vacuum for 5 hours and final samples were stored at −20°C prior to use.

### Aggregation Procedures

HFIP-treated Aβ(1-42) was resuspended in dimethyl sulfoxide and subsequently diluted in the following aggregate forming buffers until the specified concentration was reached. Buffer 1: 50 mM Tris, 150 mM NaCl, pH 8; Buffer 2: 150 mM NaCl, 10 mM NaH_2_PO_4_, 1 mM ethylenediaminetetraacetic acid (SSPE), pH 7.4; Buffer 3: 15 mM NaH_2_PO_4_ 7H_2_O, 5 mM NaH_2_PO_4_ H_2_O, 50 mM NaCl (phosphate), pH 7.4; Buffer 4: 10 mM phosphate buffer, 2.7 mM KCl, 137 mM NaCl, pH 7.4 (PBS). Solutions were pH adjusted using concentrated HCl. ThX or ThT was then added to a final concentration of 5 μM. ThX and ThT concentrations were determined by a Cary 60 (Agilent Technologies) absorption spectrophotometer using extinction coefficients of 31130 M^-1^cm^-1^ and 30538 M^-1^cm^-1^ at 420 and 412 nm, respectively.

### Vesicle Preparation

Large unilamellar vesicles containing 1-palmitoyl-2-oleoyl-glycero-3-phosphocholine (POPC) and Biotin PE lipids (POPC, Avanti Polar Lipids) were prepared via extrusion. DiI and DiD were purchased from Life Technologies and used without additional purification. Briefly, the lipids and dye combinations as specified in the text and **Figure S3** were suspended in chloroform before the solvent was evaporated under nitrogen flow. The resulting lipid film was then resuspended in PBS (pH 7.4) buffer and vortexed. Vesicles were then prepared by extrusion of the lipid solution through a polycarbonate membrane filter of 100, 200 and 400 nm pore size to produce vesicles of 100, 200 and 400 nm diameter respectively. Dynamic light scattering (Zetasizer, Malvern Instruments) was used to quantify vesicle diameters prior to use.

### Fluorescence Spectroscopy

Fluorescence emission spectra obtained from ThX and ThT in the presence of Aβ(1-42) were acquired using a Fluoromax-4 spectrophotometer (HORIBA) with 440 nm excitation. Time-dependent variations in ThX and ThT emission were recorded using a FLUOstar Omega (BMG Labtech) plate reader equipped with a temperature control unit. Here, samples were sealed into 96 well plates (Corning) and excited at 448 nm. Fluorescence emission was then detected at 520 nm using a 520-10 (BMG Labtech) emission filter. 20 measurements were acquired at each time point, and data points were collected every 6 minutes. The temperature was maintained at 37°C under all conditions. Variations in ThT and ThX emission intensity, I, were fitted to an expression of the form 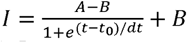 where A and B are the initial and final intensities, t_0_ is the time at which 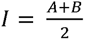 and dt is the time step.

### Time Correlated Single Photon Counting

Time-resolved fluorescence spectroscopy on solutions containing ThX and ThT was performed using a FluoTime300 time-correlated single photon counting spectrophotometer equipped with a hybrid PMT detector (PMYA Hybrid 07, Picoquant). Time-resolved fluorescence decays were measured under magic angle conditions using pulsed excitation at 405 nm (LDH-P-C-405, Picoquant) with repetition rates in the range 50 – 80 MHz. Fluorescence emission decays at 487 nm, corresponding to the peak of the detected ThX and ThT emission, were collected until 10^4^ counts accumulated at the decay maximum. Fluorescence decay curves were then fitted by iterative deconvolution of the instrument response function and the observed fluorescence decay using a multi-exponential decay function of the form 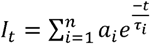 where I_t_ is the intensity at time, t, normalized to the intensity at t = 0, and t_i_ and a_i_ represent the fluorescence lifetime and fractional amplitude of the i’th decay component. The quality of the fit was judged based on the convergence of the reduced chi-squared.

### Scanning Electron Microscopy

Scanning electron microscopy was performed using a JEOL JSM 7800-F system operating at 5 kV. 10 μM of monomeric Aβ(1-42) was incubated in PBS buffer (pH 7.4) in the absence and presence of 5 μM ThX at 37°C until aggregation was reached. Prior to imaging, aggregated samples were diluted in deionised water to an Aβ(1-42) concentration of ∼ 1 nM and 3-5 μL volumes deposited onto a silicon wafer (PI-KEM Ltd). The solution was subsequently evaporated at room temperature, and the substrate sputtered with a 5 nm Pd/Pd layer. Images were then analysed using Fiji version 1.54f and amyloid aggregates identified using multi-Otsu thresholding. Particle circularities and Feret diameters were then calculated using the Particle Analysis plugin. Briefly, Feret diameters correspond to the longest calliper distance on the region of interest, and particle circularities, *φ*, were estimated according to 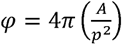 where A is the observed area and p is the particle perimeter. Here, ϕ = 1 indicates a perfect sphere or circle, whereas values approaching 0 indicate an increasingly elongated polygon.

### Total Internal Reflection Fluorescence Microscopy

Microfluidic flow cells were constructed as previously described^15^, flushed with 0.01 % (v/v) poly-l-lysine hydrobromide and incubated for 10 minutes at room temperature. Flowcells were subsequently washed with buffer solution prior to the incubation of Aβ solutions containing 5 μM ThX or ThT. Imaging was then performed using a custom-built TIRF microscopy setup^15^. Briefly, we performed TIRF imaging using an inverted Nikon Eclipse TI microscope containing a CFI Apo TIRF 100 x NA 1.49 oil-immersion objective lens (Nikon). Samples were mounted on an x-y translation stage and the z-axis controlled by a Nano-LPS300 positioner (Mad City Labs). Excitation was provided via a TEM00 445 nm or 488 nm Obis laser lines (Coherent). Emission was then separated from the excitation line using dichroic and emission filters (ET525/50m, T565lpxr, Chroma) and imaged on a back-illuminated Prime 95b CMOS camera (Photometerics) cooled to −30°C. Images of 25 x 50 μm fields of view (50 nm pixel size) were acquired with an exposure time of 50 ms. Images were collected as Tagged Image File Formats and analysed in Fiji (version 1.54f).

## Results

### ThX as a probe of Aβ(1-42) aggregation

The fluorescence emission spectrum of 5μM ThX acting on Aβ(1-42) *in vitro* was first assessed and compared to the response obtained from ThT under identical solution conditions. ThT has little impact on Aβ self-assembly kinetics and minimally self-quenches at concentrations below 20 μM, and thus 5 μM was chosen here as an appropriate starting point^21^. As previously reviewed, rotational immobilization of ThT around the central carbon-carbon bond preserves its excited state and relaxation to the ground state via twisted intramolecular charge transfer leads to an enhancement of its fluorescence quantum yield^19^. By extension, Aβ(1-42) fibrils present ThT binding sites that effectively “lock” the bound dye, resulting in a fluorescence emission enhancement at 480 nm **(Figure 1a)**. Indeed, we observed a progressive increase in ThT fluorescence as freshly prepared Aβ(1-42) monomers were aggregated in PBS buffer (pH 7.4) over the course of 24 hours (Figure 1a). ThX also displays the characteristics of a molecular rotor that becomes locked upon binding, however, the brightness, defined here as the total integrated emission intensity per unit time, increased 2.5 fold compared to ThT after the same incubation period, likely due to enhanced conformational restriction^40^ (Figure 1b).

**Figure 1.**
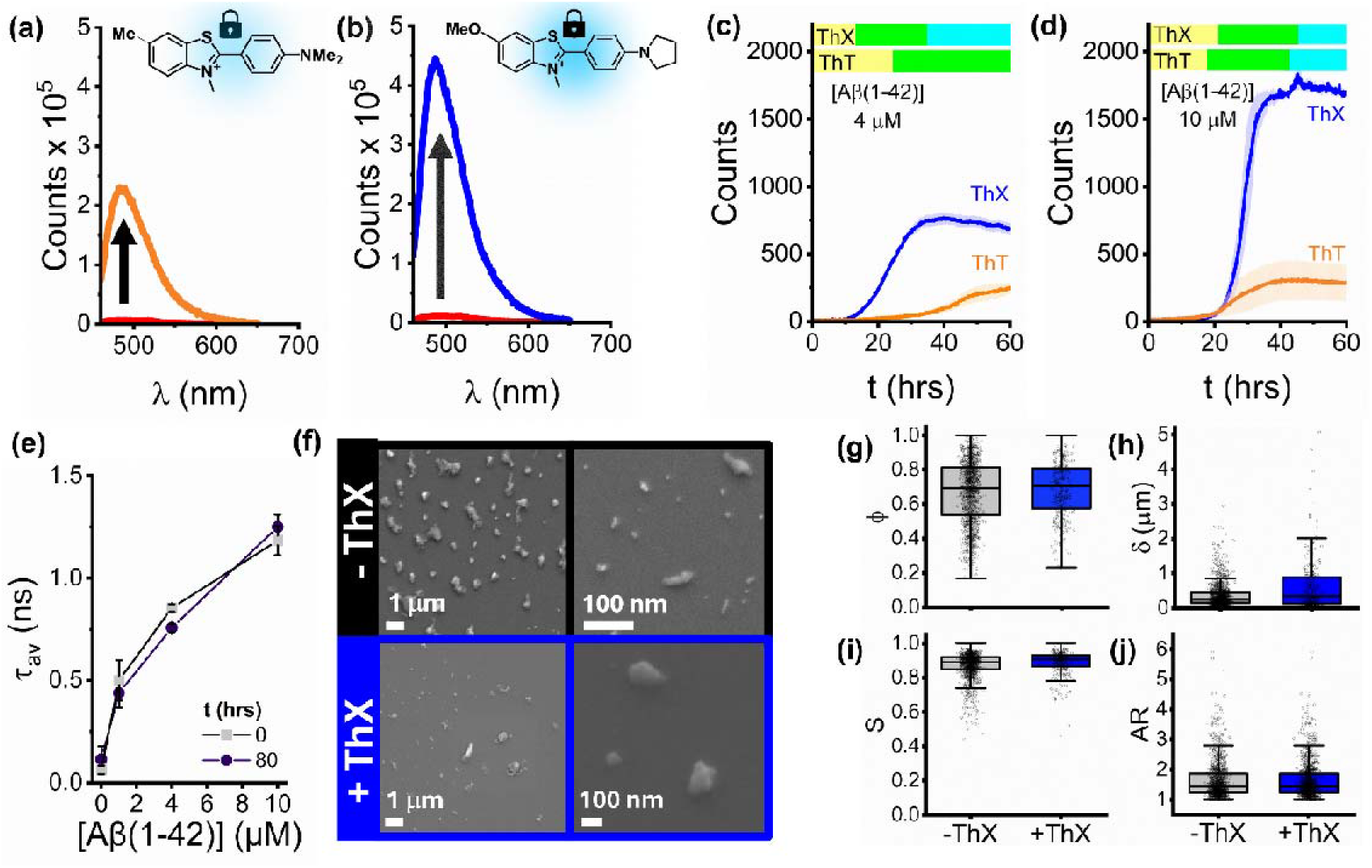
ThX as a probe of Aβ(1-42) aggregation. Fluorescence emission spectra of (a) 5 μM ThT in the presence of 10 μM Aβ(1-42) before (red) and after (orange) aggregation. (b) Corresponding emission spectra obtained from 5 μM ThX in the presence of 10 μM Aβ(1-42) before (red) and after (blue) aggregation. In (a) and (b) aggregates were grown in PBS buffer (pH 7.4) and λ_ex_ = 440 nm. Insets: chemical structures of ThT and ThX. The binding of the probes to Aβ(1-42) aggregates locks rotation of the central C-C bond resulting in a fluorescence enhancement. (c) Representative variation in fluorescence emission intensity (λ_ex_ = 440 nm, λ_em_ = 520 nm) of 5 μM ThT (orange) and 5 μM ThX (blue) in the presence of 4 μM of pre-aggregated Aβ(1-42) at 37°C in PBS (pH 7.4). The yellow, green and blue bars indicate the lag, growth and saturation phases. (d) The corresponding variations in fluorescence intensity upon incubation with 10 μM Aβ(1-42). The solid lines and shaded areas represent the mean and standard error of the mean obtained from three experimental runs. (e) Variation in the amplitude-weighted average fluorescence lifetime obtained from 5 μM ThX as a function of Aβ(1-42) concentration before (t = 0 hours) and after (t = 80 hours) aggregation in PBS buffer (pH 7.4). (f) Representative SEM images of Aβ(1-42) aggregates grown in the absence (top row) and presence (bottom row) of ThX. Comparative box plots summarizing the relative variation in (g) circularity, ϕ (h) Feret diameter, δ, (i) solidity, S and (j) aspect ratio, AR, of aggregates grown in the absence (N = 1321, grey) and presence (N = 927, purple) of 5 μM ThX. Boxes represent the interquartile range, the solid line inside the boxes represents the median and the whiskers represent the 5^th^ and 95^th^ percentiles.

We also monitored the aggregation of Aβ(1-42) in real-time using ThX as a reporter, comparing the fluorescence response to ThT. In both cases, the formation of Aβ(1-42) aggregates in PBS buffer from an initial monomer concentration of 4 μM followed characteristic sigmoidal growth curves comprising an initial lag phase, aggregate growth phase, and saturation phase (Figure 1c, Figure S1). A signal with intensity of 5 % above baseline was reached after 10 hours in the case of ThX and 25 hours for ThT indicating that, under the conditions tested, ThX has capacity to detect Aβ(1-42) aggregates at earlier time points, in line with previous work^40^. The mid-point of the sigmoidal curve, which defines the timescale of the transition from the lag to saturation phase, was found to be ∼22 hours in the case of ThX and ∼43 hours for ThT. The corresponding rate of aggregation, defined by the slope of the curve at the mid-point, was 4.6 times higher for ThX than for ThT, and the magnitude of the ThX emission intensity at the end-point of the self-assembly process increased by a factor of 3. When ThX and ThT reported on Aβ(1-42) aggregation from a higher starting concentration of 10 μM, a signal of 5 % above baseline was reached after ∼14 hours, and similar mid-points (∼35 hours) were reached. However, the rate of ThX enhancement increased 15-fold by comparison to ThT, and the final-stage ThX intensity was 6-fold larger in magnitude (Figure 1d, **Figure S1**). There could be multiple different reasons for these observations including (i) an improved binding affinity, (ii) an enhanced quantum yield when bound, (iii) faster binding kinetics, (iv) higher specificity for Aβ(1-42) morphologies, (v) greater binding capacity or (vi) combinations of these effects in solution, and the enhanced brightness of ThX observed under both cases at the end-point underscore its superior photophysics.

To further characterize the ThX-Aβ(1-42) interaction, we also performed picosecond time-resolved fluorescence measurements. In all cases, the time-resolved fluorescence decays obtained from ThX in the absence and presence of pre-aggregated Aβ(1-42) displayed tri-exponential decay characteristics after deconvolution from the instrument response function (Figure S2a). The tri-exponential nature of the decay likely arises from ThX experiencing multiple microenvironments, reflecting heterogeneous binding sites or aggregation states with distinct lifetime. In this context, we suggest that the fast component (< 0.2 ns) corresponds to free dye in solution, the medium component (0.4 – 0.5 ns) represents weakly bound dye and the slow component (1.5 – 2.1 ns) is characteristic of strongly bound dye within rapidly-formed aggregates. We observed that the amplitude-weighted average fluorescence lifetime of ThX increased 18-fold upon titration of HFIP pre-treated Aβ(1-42) (Figure 1e), suggesting that the variation in the excited-state properties of the fluorophore relates to interactions between ThX and early stage Aβ species that stabilize the structure and reduce non-radiative decay pathways. As the Aβ concentration increased to 10 μM, the proportion of strongly bound ThX increased ten-fold due to the rapid formation of early-stage aggregates, while the free dye component progressively decreased to ∼30 % of the initial value (Figure S2b). The increase in percentage contribution of the weakly bound component also suggests intermediate interactions, likely from transient or loosely bound ThX molecules interacting with aggregate surfaces or only partially formed structures (Figure S2b). The invariance of each lifetime component with increasing Aβ(1-42) further suggests that the microenvironments and binding modes of ThX remains constant, while the increased intensity of the weakly- and strongly-bound components, coupled with a decreased intensity of the free dye component indicates a greater number of ThX molecules interacting with Aβ(1-42) as the concentration grows **(Figure S2c).** By way of contrast, the average fluorescence lifetime of ThT under similar conditions increased only 7-fold across the titration **(Figure S2d).** The larger increase in the average fluorescence lifetime of ThX compared to ThT suggests that ThX experiences a stronger and/or more stabilizing interaction with early-stage Aβ(1-42) forms, likely due to differences in molecular structure and binding affinities. The ThX lifetime was also investigated after the solutions were incubated in PBS buffer and here the magnitude remained largely invariant after 80 hours **(Figure 1e)**. These results are important for two reasons: first, the ThX lifetime acts as an indicator of Aβ(1-42) aggregates at early time points, and second, the magnitude of the lifetime enhancement across the titration is more than 3-fold larger than that observed in the case of ThT, indicating that ThX exhibits a higher specificity and sensitivity for interaction with minimally aggregated Aβ(1-42) material. As such, our data further highlights the potential of ThX as a precise tool for quantification of species at early time points.

### ThX does not alter the morphology of final stage Aβ(1-42) aggregates

To evaluate whether the morphology of the end-stage aggregates was conserved after addition of ThX, scanning electron microscopy (SEM) images of Aβ(1-42) grown in the absence and presence of 5 μM ThX were collected. SEM images of freshly produced Aβ(1-42) aggregates grown in the absence and presence of ThX revealed structurally similar aggregated morphologies after a growth time of 60 hours (Figure 1f). A quantitative analysis of the Aβ(1-42) species grown in the absence of ThX revealed a mean circularity of 0.86 (standard deviation = 0.18, standard error of the mean = 0.01, N = 1321), which was comparable to the 0.82 value obtained for those grown in the presence of 5 μM ThX (standard deviation = 0.18, standard error of the mean = 0.01, N = 927) (Figure 1g). Feret diameters, which represent the distance between two parallel planes touching opposite ends of the aggregate, and provide a measure of overall particle dimension, were also in good agreement, with medians of 0.25 μm recovered for Aβ(1-42) aggregates grown in the absence of ThX and 0.34 μm measured for those in its presence (Figure 1h). We also note the mean solidity, defined as the ratio of the aggregate area to its convex hull area was comparable (0.88) between conditions (standard deviations = 0.11/0.07 (-ThX/+ThX); standard errors of the mean = 0.003/0.004) (Figure 1i), and in both cases, the major axes were 1.4 - 1.6 times longer than the minor axes, consistent with elongated aggregate morphologies (Figure 1j). In all cases, Mann Whitney U tests confirmed no statistically significant differences between groups at the 0.05 level. Taken together, these results indicate that the addition of ThX does not significantly alter the morphology or structural characteristics of the end-stage Aβ(1-42) aggregates, further supporting the assertion that ThX can be used as a probe without perturbing the native *in vitro* aggregation process. We also note that this result is in agreement with previous reports indicating Thioflavin-based probes have little impact on aggregation at concentrations below 20 μM^21^.

### ThX outperforms ThT as a probe of Aβ(1-42) aggregation

The assertion that ThX outperforms ThT as a sensor of Aβ(1-42) aggregates was further confirmed by imaging single aggregates using total internal reflection fluorescence (TIRF) microscopy. Here, Aβ(1-42) aggregates grown in the presence of 5 μM ThX and 5 μM ThT were extracted from solution at the end-point of the self-assembly process, non-specifically immobilized onto a poly-l-lysine coated coverslip and imaged under 445 nm excitation (Figure 2a, b). Individual aggregates were extracted for analysis by application of a binary mask to a Gaussian blurred image (Figure 2c), and as shown in Figure 2d we observed ∼3-fold more species per field-of-view by ThX fluorescence compared to ThT. With respect to the latter, a paired sample t Test indicated at the p = 0.05 level, the difference between the number of detected species by ThX is significantly different to the number detected by ThT. The integrated single particle intensity was also found to be ∼2.8 times higher in the case of ThX (mean = (4.4 ± 1.0) x 10^5^ photons) upon comparison to ThT stained aggregates under identical conditions (mean = (1.6 ± 0.7) x 10^5^ photons) (Figure 2e), in agreement with the ensemble observations shown in Figure 1c. A Mann Whitney U Test further indicated statistically significant differences at the p = 0.05 level. In this case, pre-incubation of the dye with Aβ(1-42) monomers leads to an enhanced signal per aggregate at the end of the self-assembly process because of effective incorporation of the probe into β-sheet rich aggregates as they form. We also note that the mean aggregate intensity, which normalizes the integrated intensity for the area extracted from the mask, and which provides information on the relative ThX abundance, scaled with ThX concentration in the range 0.1 – 100 μM (Figure 2f). This behaviour further highlights the sensitivity of ThX to variations in the initial probe concentration, and we note that aggregates were detectable at concentrations less than 0.5 μM. This observation is particularly important because it demonstrates that ThX retains the capacity to detect Aβ(1-42) aggregates at substantially reduced probe concentrations, extending the accessible operating range well beyond that typically associated with ThT^21^. Such performance may be advantageous when working with low-abundance aggregate populations, where maximizing probe sensitivity while minimising the concentration of exogeneous fluorophore is desirable. The observed scaling of the mean intensity with ThX concentration also suggests minimal self-quenching effects, further supporting the utility of ThX for detecting and quantifying Aβ(1-42) aggregates with high fidelity across a broad dynamic range. Even though extrinsic probes have been shown to alter aggregate morphologies, our SEM (Figure 1f-j) and analysis of particle point spread function circularity via fluorescence (Figure 2g) broadly indicate minimal differences between ThX and ThT stained species, suggesting the variations in the intensity distributions arise due to interactions between the respective probes and the corresponding aggregates. Importantly, the three-fold increase in the number of individually resolved aggregates detected using ThX demonstrates its enhanced fluorescence response translates into improved access to heterogeneous aggregate populations at the single-particle level. This is particularly relevant when the abundance and intensity of individual species may otherwise limit their detection and quantification.

**Figure 2.**
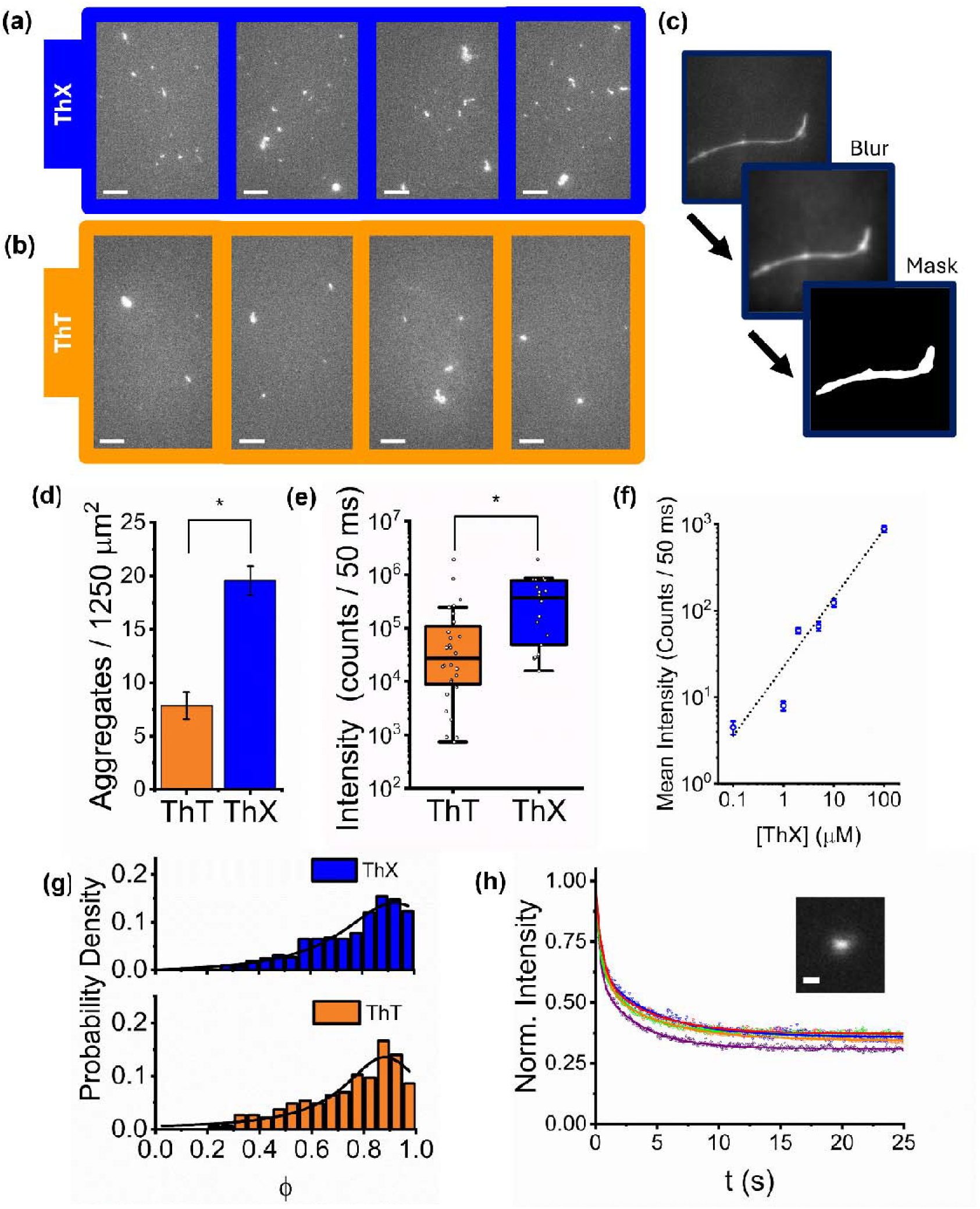
Detection of single ThX- and ThT-stained Aβ(1-42) aggregates. Representative wide-field TIRF images of (a) ThX and (b) ThT stained Aβ(1-42) aggregates at the end-point of the aggregation process. Scale bars = 5 μm (λ_ex_ = 488 nm). (c) Single aggregates were extracted for analysis after a binary mask was applied to Gaussian blurred images. (d) Comparative bar-plot summarizing the mean number of detected aggregates per 25 x 50 μm field of view. (e) Box plots summarizing the variation in integrated particle intensity obtained from single ThX and ThT labelled Aβ(1-42) aggregates (λ_ex_ = 445 nm). Boxes represent the interquartile range, the solid line inside the boxes represents the median and the whiskers represent the 5^th^ and 95^th^

When individual ThX-stained Aβ(1-42) aggregates were imaged under high-intensity excitation conditions, the integrated intensity trajectories best fit to bi-exponential photobleaching decays characterized by fast and slow time constants of ∼0.02 s and 0.2 s, respectively (Figure 2h). Interestingly, all traces plateaued at ∼25 % of the initial intensity rather than decaying to background. This observation likely arises from a dynamic equilibrium between the photobleaching of ThX-bound molecules and replenishment of fluorescence by free ThX in solution binding to available sites on the aggregates. The slow off-rate of ThX is also a key factor contributing to the observed bleaching signal, as bound molecules photobleach faster than they dissociate, limiting the replenishment of sites by free ThX. Furthermore, the on-rate for ThX binding effectively competes with photobleaching in the steady state, resulting in a residual percentiles. Bars joining pairs of groups and the asterisks over them denote statistically significant differences at the p = 0.05 level. (f) Variation in mean particle intensity as a function of ThX concentration (λ_ex_ = 445 nm). Error bars represent the standard error of the mean from technical repeats. The solid dashed line represents a linear fit. (g) Population variation in aggregate circularity (top: ThX, N = 416; bottom: ThT, N = 186). (h) Representative time-dependent variation in normalized integrated ThX fluorescence intensities obtained from 5 individual aggregates. Solid lines represent corresponding fits to biexponential decay functions. Inset: TIRF image of a single bleached aggregate (scale bar = 1 μm).

While the biological relevance of the Aβ(1-42) species quantified here in the context of Alzheimer’s disease remains to be fully established, it is worth noting that the aggregates grown under identical conditions to those shown in Figures 1 and 2 have the ability to perturb model-membrane vesicles, indicating that the species produced *in vitro* have the potential to induce neurotoxic membrane damage^41^. Indeed, emerging evidence suggests that pre-fibrillar aggregates and oligomers influence the integrity of lipid bilayers, effectively destabilizing, permeabilizing and altering the structure of the membrane^42^. In this case, we used a Förster resonance energy transfer (FRET) based approach^43, 44, 45, 46^ to investigate the membrane-interacting properties of the Aβ(1-42) aggregates generated in this study. Here, variations in the FRET efficiency obtained per immobilized vesicle provide a readout of changes in the spatial organisation of membrane-associated fluorescent probes, allowing us to assess the extent to which Aβ preparations perturb the vesicle membrane. We confirmed that phosphocholine vesicles of varying size and curvature were induced to swell after addition of the pre-formed aggregates, as evidenced by a progressive shift in population FRET distributions to lower values, and corresponding increase of 18-29 % in probe separation from an initial value centred on 5.3 nm (Figure S3). While the precise mechanisms of the membrane swelling observed here need to be fully established, we speculate that the process could involve the insertion of Aβ(1-42) aggregates into the bilayers, lipid partitioning, the disruption of vesicle integrity and the subsequent influx of ions and water, leading to osmotic swelling. It is also possible that the disruption process may involve Aβ(1-42) induced lipid reorganization, further compromising membrane stability. Nevertheless, these findings provide evidence of Aβ activity.

### Wide-range probing of Aβ(1-42) aggregation using ThX

Aβ(1-42) aggregation rates and final aggregate morphologies are sensitive to local environmental factors and therefore the solution conditions are critical for stimulating or inhibiting aggregate growth^13, 47, 48^. Building on our previous observations, we next tested the possibility of using ThX to monitor the aggregation of Aβ(1-42) across a wide variety of conditions known to promote the formation of distinct morphologies. Initially, we explored the aggregation of Aβ(1-42) under conditions known to promote the formation of large fibrillar-like species (50 mM Tris, 150 mM NaCl, pH 8, 37°C)^13, 47, 48, 49^. Here, the fluorescence time course of ThX followed the characteristic sigmoidal growth pattern described previously, however the mid-point occurred after only 9.5 hours, and the rate of aggregation doubled relative to the case where Aβ was incubated in PBS buffer (pH 7.4) **(Figure 3a)**. The magnitude of the ThX emission intensity at the end-point of the aggregation process also doubled by comparison **(Figure S4)** which may indicate a higher degree of β-sheet formation, increased binding capacity of ThX to the fibrillar species formed under these conditions and/or a relative increase in ThX quantum yield when the dye is bound to these morphologies. Irrespective, our observations suggest that the aggregation pathway is accelerated in the Tris buffer system, likely because of enhanced electrostatic interactions and a buffering environment more conducive to fibril nucleation and elongation.

**Figure 3.**
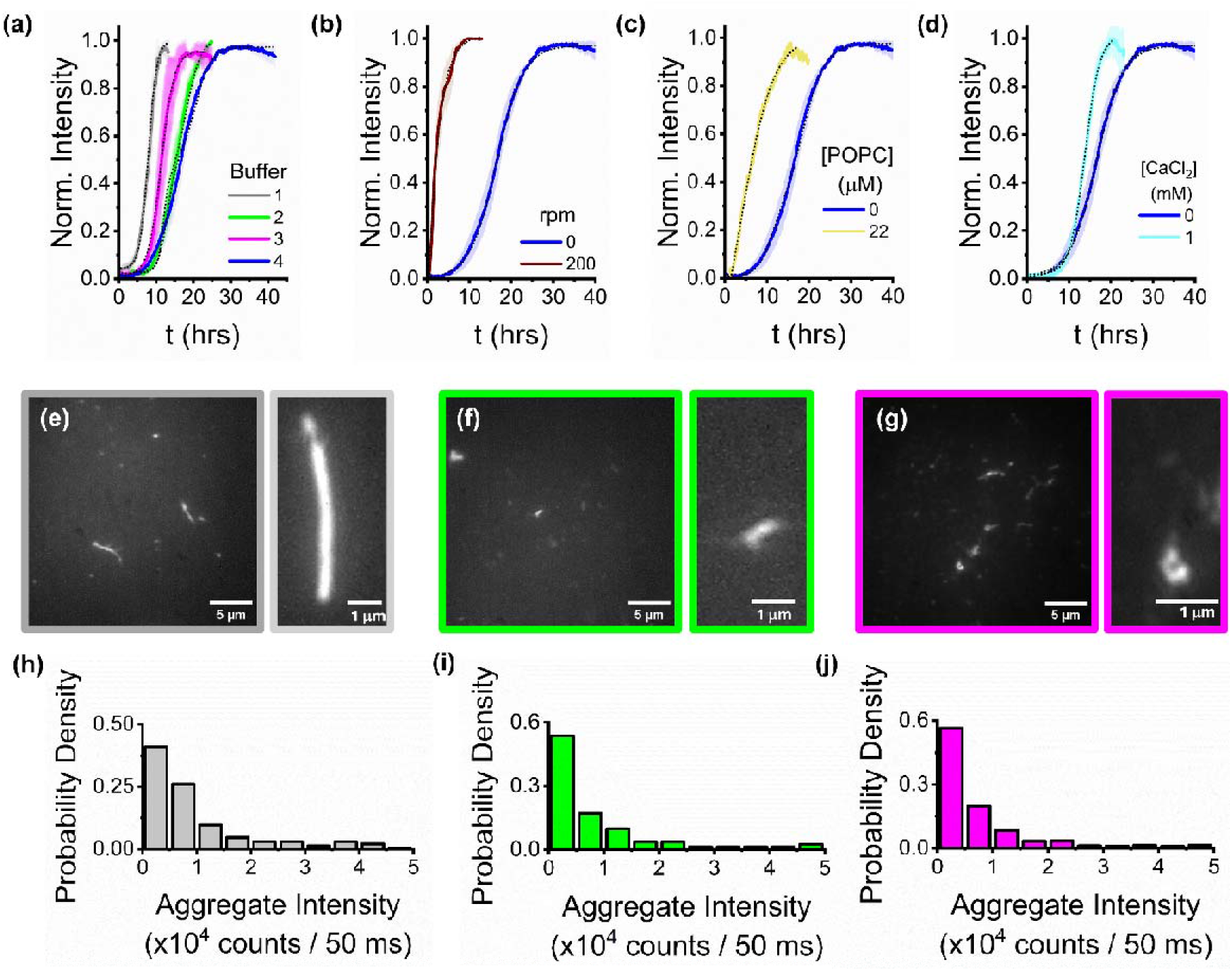
Optical fingerprints of Aβ(1-42) aggregation across a range of experimental conditions. (a) Normalized variation in fluorescence emission intensity (λ_ex_ = 440 nm, λ_em_ = 520 nm) of 5 μM ThX in the presence of 10 μM Aβ(1-42) in Buffer 1 (50 mM Tris, 150 mM NaCl, pH 8; grey), Buffer 2 (SSPE, pH 7.4; green), Buffer 3 (20 mM Phosphate, pH 7.4, magenta) and Buffer 4 (PBS, pH 7.4, blue). Also shown are the variations in fluorescence emission intensity when ThX was incubated with 10 μM Aβ(1-42) in Buffer 4 in the absence (blue) and presence of (b) orbital shaking (brown), (c) 200 nm sized POPC vesicles (yellow) and (d) 1 mM CaCl_2_ (cyan). Solid lines and shaded areas represent the mean and standard error of the mean. Dotted lines correspond to sigmoidal fits to the experimental data. All experiments were performed at 37°C. (e-g) Representative TIRF images of ThX-labelled Aβ(1-42) aggregates at the end point of the aggregation process in Buffers 1 (grey), 2 (green) and 3 (magenta) (λ_ex_ = 488 nm) (h-j) Histograms summarizing the variation in intensity of single ThX- labelled Aβ(1-42) aggregates in Buffers 1 (N = 239, grey), 2 (N = 82, green) and 3 (N = 645, magenta).

Given that Aβ is excreted into the extracellular environment, we also evaluated the fluorescence response of ThX acting on 10 μM Aβ(1-42) in SSPE buffer (pH 7.4) at 37°C. Here, SSPE is considered an excellent mimic of the extracellular environment because it contains sodium chloride and phosphate, and the pH is comparable to extracellular fluid. Additionally, EDTA in SSPE chelates divalent cations, preventing metal-ion induced aggregation. Following previous protocols known to produce small pre-fibrillar structures^50, 51^, we identified that the mid-point of the aggregation growth curve shifted to 15 hours (Figure 3a), the aggregation rate was accelerated by 40 %, and similar end-point intensities were reached relative to the PBS case (Figure S4). In line with previous observations^52^, we also observed that phosphate buffer (20 mM phosphate, pH 7.4, 37°C) accelerated Aβ(1-42) aggregation by a similar amount (Figure 3a), though the overall magnitude of the ThX intensity enhancement was similar to the case where Aβ(1-42) was aggregated in SSPE buffer (Figure S4). End-stage aggregates obtained under each growth condition were also identified via single-aggregate TIRF imaging as shown in Figures 3e-g. A quantitative analysis of the single-aggregate intensities measured under fibril forming conditions, SSPE and phosphate buffer also revealed similar population intensity distributions, with > 60 % of species displaying aggregate intensities in the range (0.1-10)^4^ photons across the measurement timescale (Figure 3h-j).

In addition to environmental and buffer conditions, many studies have also demonstrated that Aβ aggregation rates, timescales, and structures are altered by protein-protein interactions at liquid-air and liquid-liquid interfaces. In the case of the former, agitation leads to the formation of liquid-air interfaces onto which Aβ can more rapidly self-assemble^13, 53, 54^, and in the case of the latter, Aβ aggregation propensity is accelerated by interactions with lipid membranes of varying curvature^55^. In this context, we evaluated the fluorescence response obtained from ThX in the presence of Aβ(1-42) in the absence and presence of agitation, and separately, 200 nm sized vesicles composed of phosphocholine. As shown in Figure 3b, we observed the saturation phase occurred after only 10 hours of incubation and the aggregation rate increased 5-fold when the sample was continuously agitated at 200 rpm. Similarly, the mid-point of the aggregation curve shifted to 7 hours in the presence of 200 nm sized vesicles composed of POPC, though the rate remained largely invariant (Figure 3c, Figure S5). While the underlying mechanisms of the Aβ(1-42)-vesicle interaction require exploration, the data shown in Figure S3 and Figure 3c supports a model in which Aβ(1-42) oligomerization, triggered by interactions on the membrane, and Aβ-induced vesicle swelling, are tightly correlated^56^. To be certain that the observed ThX signals arose as a consequence of Aβ(1-42) aggregation, and not via photophysical artefacts induced by the solution or conditions used, we also evaluated the fluorescence response of ThX in each of the buffer conditions tested and found that in the absence of Aβ(1-42), the signals were minimal and remained invariant across the measurement timescale (Figure S6). It is, however, worth noting that when ThX was incubated with POPC vesicles, we observed a higher overall background signal, most likely due to nonspecific ThX-lipid interactions.

While the physiological factors that influence the formation of neurotoxic Aβ(1-42) species are not entirely clear, emerging evidence also suggests that calcium can alter the aggregation propensity of pre-fibrillar species and increase the rate of conversion from protofibrils to mature aggregates at concentrations (1 – 2 mM) comparable to those in the brain’s extracellular fluid^57^. We therefore also explored the potential for ThX to monitor Aβ(1-42) aggregation in calcium-rich solution to mimic the extracellular environment of the brain. In the absence of calcium, we recovered an aggregation mid-point of 27 hours that shifted to ∼24 hours in the presence of 1 mM (Figure 3d), and observed that the aggregation rate increased by a factor of 2. While we acknowledge that the current measurements do not reveal whether ThX directly competes with Ca^2+^ for Aβ(1-42) interactions, the recovered data is also in line with previous findings that imply high concentrations of metal ions, including Ca^2+^, promote the formation of neurotoxic protein aggregates linked to neurodegenerative disease^58, 59^. Combined with Ca^2+^ dysregulation in the ageing Alzheimer’s disease brain^60^, we speculate that such species may play an important role in the accelerated onset of Aβ(1-42)-related pathology, and that ThX provides a platform to further elucidate these interactions *in vitro*.

## Discussion

Detecting and characterizing Aβ(1-42) aggregates has become increasingly important for understanding the molecular level events that lead to neurodegeneration and for the development of novel therapeutics targeting the amyloid pathway. Unfortunately, conventional probes such as ThT are either insensitive to early stage oligomers or they suffer from severe limitations, such as poor photophysical properties and multiple binding modes. Thus, advancing our understanding of Aβ(1-42) self-assembly, particularly at the earliest stages, demands the development of highly-sensitive probes with improved binding and photophysical properties.

In this work we highlight the performance of ThX, and identify that it has potential to fill this critical gap by effectively outperforming ThT. Based on our findings and others^40^, the ThX assay represents a robust and easy-to-implement alternative to ThT-based methods for the real-time monitoring of Aβ(1-42) aggregation *in vitro*, and for the characterization of oligomeric species at the single-particle level. Importantly, the assay operates well over a broad range of environmental conditions, and we provide evidence to suggest that ThX outperforms ThT in terms of overall signal amplitude and ability to bind early-stage species. The ability to visualize single aggregated species, and indeed access heterogeneity within the Aβ pool, holds enormous promise for better quantifying Aβ aggregation pathways, mechanisms and modes of interaction. The variation in the excited-state fluorescence lifetime of ThX also serves as a valuable tool for quantifying early Aβ(1-42) forms. We envisage therefore that combinations of ThX-based steady-state, time-resolved and single-particle fluorescence spectroscopy could be insightful for not only quantifying initial starting concentrations but for monitoring the evolution of the system in real-time. Importantly, the three-fold increase in individually resolved aggregates observed using ThX demonstrates that the enhanced fluorescence response translates into improved single-particle detection and access to aggregate heterogeneity. Together, these findings suggest that the principal advantage of ThX is not simply increased brightness, but rather its ability to improve the sensitivity and accessibility of otherwise hidden aggregate species.

In principle, the ThX approach should enable Aβ(1-42) inhibitor screening, though we note that care should be taken to ensure that the molecule does not interfere with the peptide, compete with inhibitor binding nor experiences variations in affinity constant under the conditions used. There are also other considerations with respect to the use of ThX for certain applications. For instance, the ability of ThX to generally bind β-sheet rich structures common across a range of neurotoxic aggregates likely prohibits its use as a differentiator between Aβ(1-42) aggregates versus others composed of different neurotoxic peptides within the same solution. Nevertheless, ThX overcomes limitations associated with the use of covalently-tagged peptides, and we envisage that the protocols presented here may be adapted for implementation as a tool to explore the effectiveness of next-generation therapeutics, and for continuous large-scale analytical determinations. Although we have demonstrated the potential of ThX using exclusively Aβ(1-42) as a test-case for protein aggregation, we also expect the dye will be applied to investigate the aggregation mechanisms of several other misfolded peptides implicated in neurodegenerative disease, including tau and phosphorylated variants in Alzheimer’s disease and prions implicated in spongiform encephalopathies. Future studies should also be aimed at investigating the extent to which ThX can distinguish early oligomeric populations from mature- and pre-fibrillar species across different neurotoxic pathways.

## Conclusions

Ensemble and single-particle fluorescence-based approaches have provided a wealth of information regarding the mechanism of neurotoxic peptide aggregation, but major limitations associated with conventional fluorescence sensing demand the development and implementation of new experimental approaches. Here we evaluated the fluorescence response of the extrinsic probe ThX, a derivative of the widely-used ThT, as an indicator of Aβ(1-42) aggregation. We demonstrate that ThX outperforms ThT in terms of binding affinity and signal magnitude, and we highlight its ability to monitor early-stage Aβ(1-42) aggregates *in vitro* across a broad range of experimental conditions. Importantly, ThX facilitates the detection of β-sheet rich Aβ(1-42) species at earlier time points than ThT under the conditions tested, and provides enhanced access to aggregate heterogeneity through single-particle fluorescence imaging. Not only does the ThX assay constitute a powerful and straightforward approach for quantifying aggregation rates and oligomer intensity distributions in solution, but the excited state lifetime also provides a quantifiable metric for lag-stage Aβ(1-42) aggregate determination. We anticipate that our current demonstration will be a starting point for addressing many important aspects of Aβ(1-42) self-assembly *in vitro* and may facilitate investigations targeting the growth and inhibition of neurotoxic oligomers. We also expect the ThX assay to be applicable beyond the Aβ(1-42) system studied here and become a useful tool for the real-time probing of misfolded peptides implicated across a range of neurodegenerative disorders, and for the evaluation of next-generation inhibitors, even in complex biofluids such as cerebrospinal fluid or plasma.

## Acknowledgements

S. D. Q. thanks Alzheimer’s Research UK (ARUK-RF2019A-001) and EPSRC (EP/V034030/1) for support. The authors also thank Prof. Thomas Krauss (University of York, UK) for use of SEM facilities, and Prof. Daniela Barillà (University of York, UK) for use of DLS.

## Author Contributions

L. G. D. formal analysis, investigation, methodology, validation, visualization, writing – review & editing; J. A. L. H. formal analysis, investigation, writing – review & editing; T. N. S. methodology, review & editing; L. N. methodology, review & editing; D. C. formal analysis, investigation, methodology, writing – review & editing; S. F. L. methodology, resources, review & editing; M. C. L. formal analysis, supervision, methodology, review & editing; S. D. Q. conceptualization, funding acquisition, methodology, project administration, resources, supervision, writing – original draft, writing – review & editing.

