## Supporting Information for "Thioflavin X enhances fluorescence-based detection of Aβ(1-42) aggregates"

*steven.quinn@york.ac.uk

**Supporting Information**

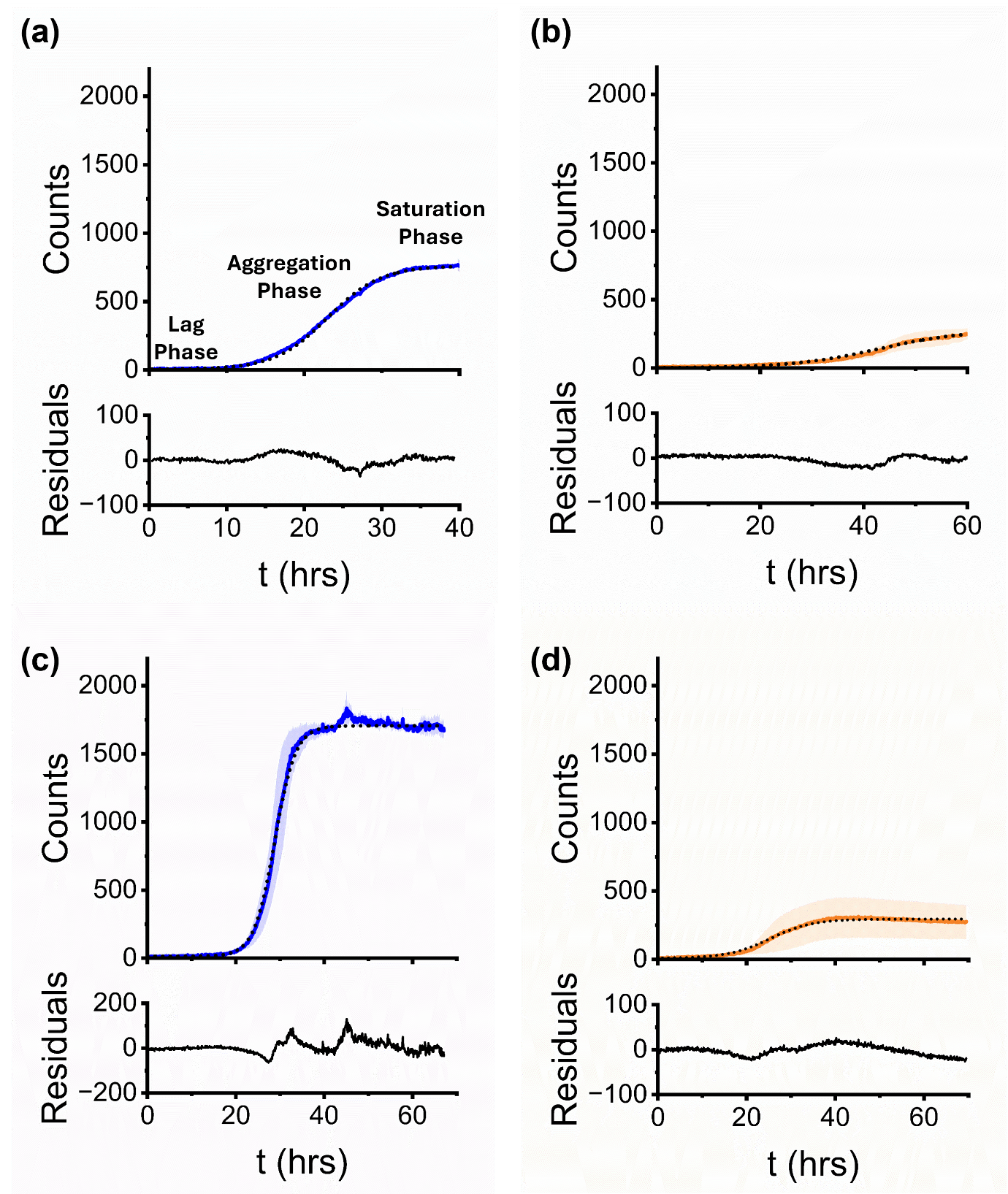

**Figure S1. Real-time probing of Aβ(1-42) aggregation using ThX and ThT**. Top panels: Representative variation in the fluorescence emission intensity (λ_ex_ = 440 nm, λ_em_ = 520 nm) of (a) 5 μM ThX and (b) 5 μM ThT in the presence of 4 μM Aβ(1-42). Also shown are the variations associated with (c) 5 μM ThX and (d) 5 μM ThT in the presence of 10 μM Aβ(1-42). Solid blue and orange lines correspond to the mean ThX and ThT intensity observed from three separated experimental runs. Shaded areas represent the standard error of the mean. Dashed black lines correspond to sigmoidal fits. Bottom panels: residuals of the fits.

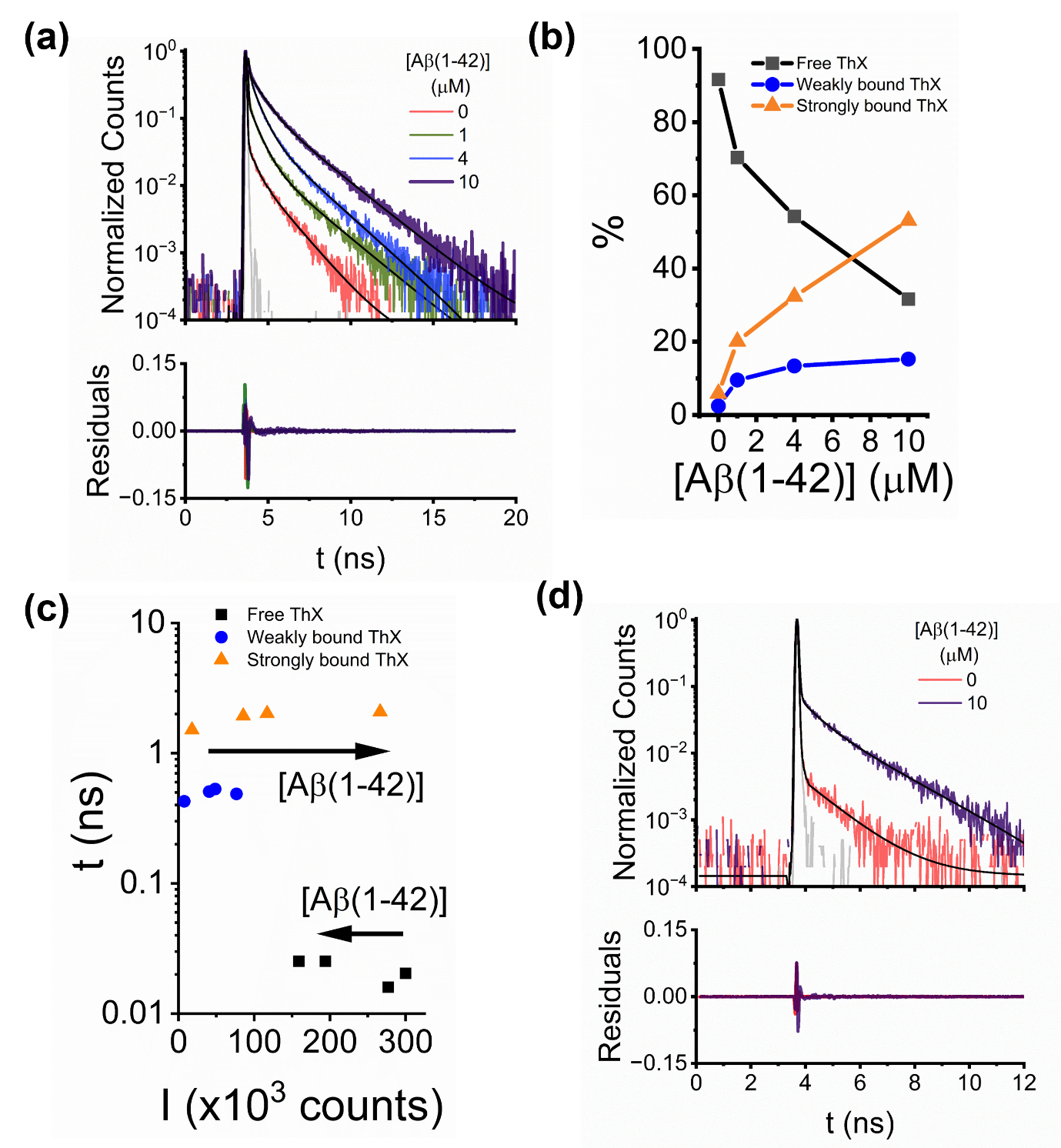

**Figure S2. ThX Lifetime Report on early-stage Aβ(1-42) oligomers.** (a) Top: normalized variation in the time-resolved fluorescence decays obtained from 5 μM ThX in the presence of 0 (red), 1 (green), 4 (blue) and 10 μM (purple) Aβ(1-42) in PBS buffer (pH 7.4). Solid black lines correspond to tri-exponential fits and the solid grey line corresponds to the instrumental response functions. Bottom: residuals of the fits. (b) The corresponding % contributions of the fast (free ThX, black), medium (weakly bound ThX, blue) and slow (strongly bound, orange) components across the titration. (c) Representative variation in lifetime and intensity of each component as a function of Aβ(1-42) concentration. (d) Top: normalized variation in the time-resolved fluorescence decays obtained from 5 μM ThT in the presence of 0 (red) and 10 μM (purple) Aβ(1-42) in PBS buffer (pH 7.4). Solid black lines correspond to tri-exponential fits and the solid grey line corresponds to the instrumental response functions. Bottom: residuals of the fits.

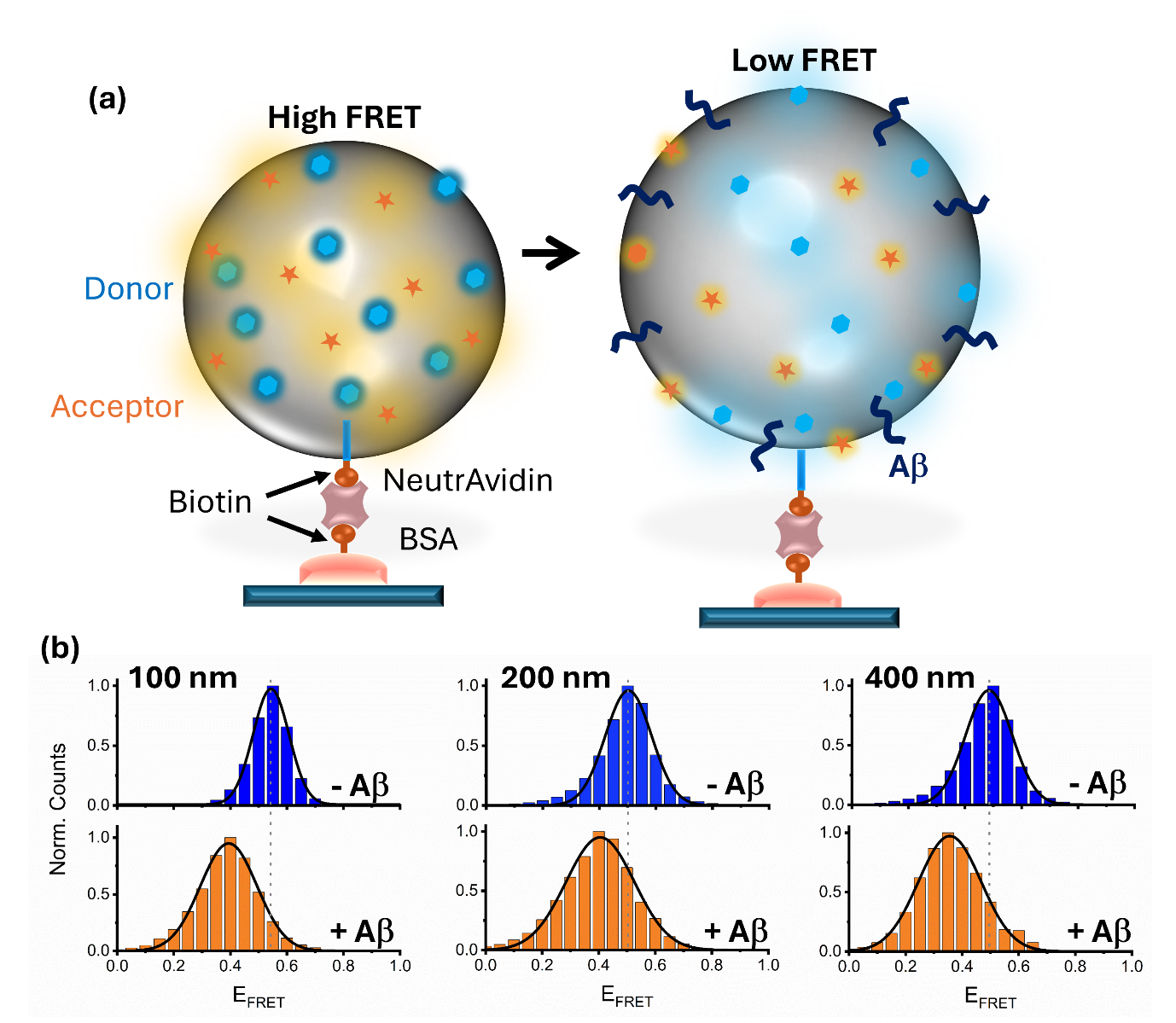

**Figure S3. Pre-fibrillar Aβ aggregates induce the swelling of single vesicles.** (a) Schematic of the FRET assay. Large unilamellar vesicles comprising 98.8 % POPC, 0.1 % DiI and 0.1 % DiD and 1 % biotinylated lipids display an apparent FRET efficiency of ~0.5. Addition of pre-formed Aβ(1-42) aggregates, leads to membrane swelling, as monitored by an increases in the mean DiI-DiD separation distance, and reduction in apparent FRET efficiency. Vesicles were immobilized to a glass substrate using biotin-NeutrAvidin interactions and the FRET efficiency from hundreds of vesicles in parallel was monitored in via TIRF microscopy (λ_ex_ = 532 nm). (b) Population FRET histograms of 100 nm, 200 nm and 400 nm (blue) sized vesicles in the absence (top panel) and presence (bottom) of 4 μM Aβ(1-42) aggregates (orange). Solid black lines represent Gaussian distributions peaking at 0.55 (Full width at half maximum, FWHM = 0.13), 0.50 (FWHM = 0.16), and 0.48 (FWHM = 0.17) for 100, 200 and 400 nm sized vesicles in the absence of Aβ, and 0.39 (FWHM = 0.19), 0.40 (FWHM = 0.24) and 0.36 (FWHM = 0.22) for those in the presence of Aβ. Dotted grey lines indicate the centre of the distributions obtained in the absence of Aβ. In all cases, N > 120.

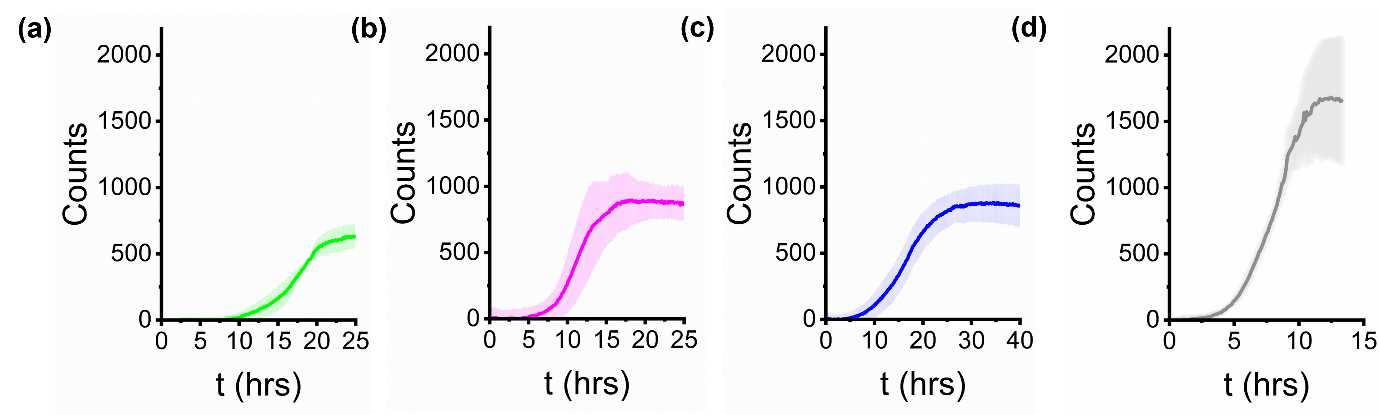

**Figure S4. Spectroscopic detection of Aβ(1-42) aggregation using ThX across a range of conditions.** Representative variation in the fluorescence emission intensities (λ_ex_ = 440 nm, λ_em_ = 520 nm) of 5 μM ThX in the presence of 10 μM Aβ(1-42) in (a) SSPE (pH 7.4), (b) 20 mM Phosphate (pH 7.4), (c) PBS (pH 7.4) and (d) 50 mM Tris, 150 mM NaCl (pH 8) buffer at 37^o^C. Solid lines correspond to the mean ThX intensity and shaded areas represent the standard error of the mean.

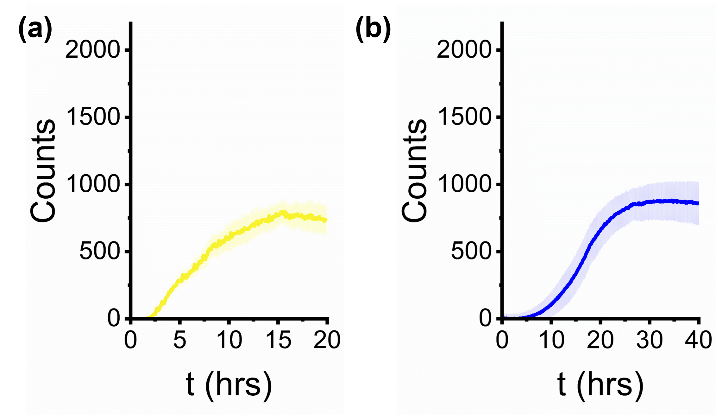

**Figure S5. Real-time probing of Aβ(1-42) aggregation using ThX in the absence and presence of vesicles.** Representative variation in the fluorescence emission intensities (λ_ex_ = 440 nm, λ_em_ = 520 nm) of 5 μM ThX in the presence of 10 μM Aβ(1-42) in the (a) presence and (b) absence of 200 nm sized POPC vesicles. Experiments were performed in PBS (pH 7.4) at 37^o^C. A final lipid concentration of 22 μM was used in (a). Solid lines correspond to the mean ThX intensity and shaded areas represent the standard error of the mean.

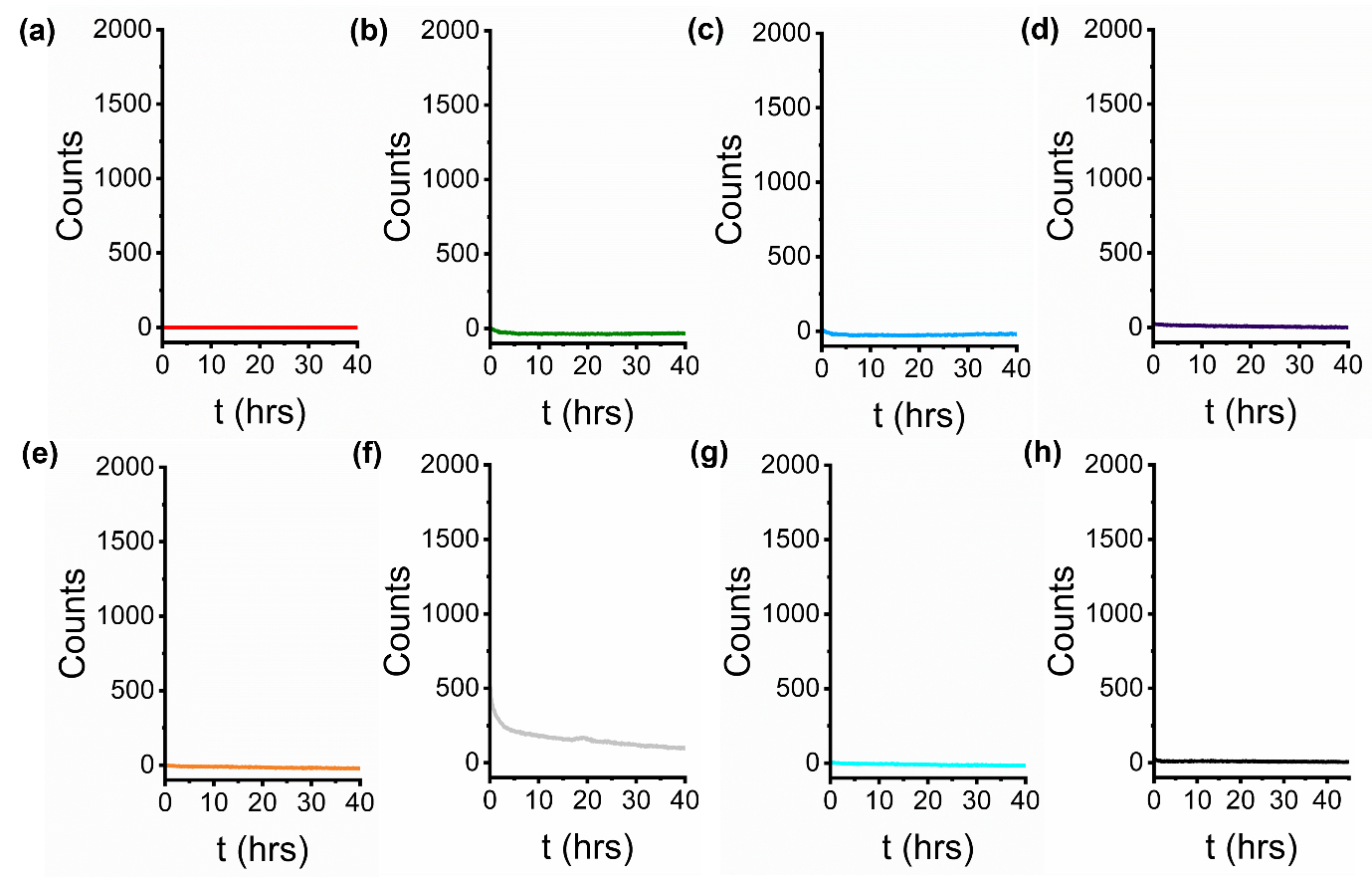

**Figure S6. ThX emission as a function of environmental condition.** Representative variation in the fluorescence emission intensities (λ_ex_ = 440 nm, λ_em_ = 520 nm) of 5 μM ThX in (a) 50 mM Tris, 150 mM NaCl (pH 8), (b) SSPE (pH 7.4), (c) 20 mM phosphate (pH 7.4) and (d) PBS buffer (pH 7.4) buffer. Also shown are the variations in ThX emission in the presence of (e) orbital shaking at 200 rpm, (f) 200 nm sized POPC vesicles (final lipid concentration = 22 μm) (g) 1 mM CaCl_2_ and (h) 1 % (V/V) DMSO. Experiments shown in (e-h) were performed in PBS buffer (pH 7.4). All experiments were performed at 37^o^C.
